# The BAF chromatin remodeler pioneers steroid-induced enhancers in Drosophila

**DOI:** 10.64898/2026.12.15.774316

**Authors:** Cassidy Danyko, Brittany N Takushi, Steven Henikoff, Kami Ahmad

**Author notes:** Corresponding authors: Steven Henikoff, Kami Ahmad.

## Abstract

The genomes of eukaryotic cells are packaged into chromatin, where DNA is wrapped around histone octamers. Gene induction thus requires the exposure of DNA sequences for RNA Polymerase II binding, and this is promoted by chromatin remodeling enzymes that unwrap histone octamers and expose DNA for transcription factor binding. A classic model of gene induction is the activation of a gene expression cascade in Drosophila melanogaster, where the insect hormone ecdysone binds the EcR nuclear hormone receptor and triggers cellular differentiation. Here, we use chromatin profiling to describe the chromatin and factor binding changes at ecdysone-induced genes and enhancers in cultured Drosophila cells. We find that, before induction, most early-inducible regulatory elements are already bound by EcR, the developmental transcription factor GAF, RNA polymerase II, and the SWI/SNF-type chromatin remodeler BAF. By profiling chromatin features in EcR mutant cells and in BAF-inhibited cells, we elucidate the dependencies between these features. A succession of histone modifications also distinguish the pre-induced and induced chromatin states of responsive regulatory elements. These experiments define the requirements for transcription factor binding and chromatin remodeling for enhancer and gene activation.

## Introduction

Hormones control and coordinate many transitions in metazoan development. Classic work detailed how steroid hormones induce metamorphosis in insects by triggering a cascade of gene expression controlled by interdependent transcription factors (Hill *et al*., 2013). These factors bind gene enhancers and promoters to regulate transcription of other transcription factors that thereby coordinate waves of gene expression, as well as the expression of effectors that execute morphogenetic change. The sequence of gene induction and repression was first described as chromosomal puffs triggered by the steroid hormone 20-hydroxyecdysone (20HE) in Drosophila (Ashburner, 1971, Ashburner *et al*., 1974); later molecular studies confirmed that puffs reflect gene induction and transcription of genes controlled by developmentally responsive enhancers (Karim and Thummel, 1991, Antoniewski *et al*., 1994). The 20HE hormone binds and activates the Ecdysone Receptor (EcR), a nuclear receptor that dimerizes with the Ultraspiracle (Usp) DNA binding protein to bind genomic sites including directly induced targets. The chromatin binding of EcR/Usp, gene expression, chromatin accessibility, and 3D chromatin organization in response to hormone have been described with genomic methods (Gauhar *et al*., 2009, Uyehara, Leatham-Jensen and McKay, 2022, Mazina *et al*., 2020, Stoiber *et al*., 2016). Since enhancers and promoters in eukaryotic genomes are packaged in nucleosomes where DNA is wrapped around histone octamers, their activation and repression requires manipulation of chromatin structure and localized alterations in histone modifications by the activated nuclear receptor complex.

To address how chromatin modulates hormone induction, we profiled multiple chromatin components in Drosophila cell culture in timepoints after hormone addition, including RNA Polymerase II (RNAPII), histone modifications, a selection of transcription factors, and components of the BAF chromatin remodeling complex. From these results, we distinguish primed enhancers that are direct targets of hormone, and induced enhancers where factor binding triggers chromatin remodeling and histone modifications. Using a small molecule inhibitor of BAF, we show that factor binding at primed responsive enhancers requires chromatin remodeling activity. These results imply that many hormone-induced enhancers are regulated not by factor binding, but by regulation of chromatin accessibility.

## Results

### The transcriptional and enhancer regulome induced by ecdysone

To define the transcriptional changes induced by the steroid hormone 20-hydroxyecdysone (20HE), we treated exponentially growing Drosophila Kc167 cultures with hormone and then sampled cells at 5 timepoints over 24 hours for CUT&Tag chromatin profiling (**Figure 1a**). Experiments were performed in duplicate, and samples and sequencing results are listed in **Supplementary Table 1**. We first used antibody for the elongating form of RNA Polymerase II phosphorylated at the serine-2 residue (RNAPII-S2p) to measure induced gene expression. For example, *Eip75B* is an early-response gene rapidly and transiently induced by ecdysone hormone (Segraves and Hogness, 1990). Examining tracks of RNAPII-S2p signal across the *Eip75B* locus reveals negligible coverage across the gene body at the pre-induction timepoint, extensive signals that appear by 1 hour after hormone addition, reaching a maximum after 4 hours, and then moderately decreasing in the 12 hour and 24 hour timepoints (**Figure 1b**). Thus, chromatin profiling of RNAPII-S2p sensitively detects transcriptional induction of this early-response gene. To assess genome-wide changes, we summed RNAPII-S2p signal across every annotated gene in the Drosophila dm6 genome assembly and compared counts to determine statistically significant changes in any pairwise comparison across the time series (**Supplementary Table 2**), identifying 1,553 genes with transcriptional changes after hormone addition. Unsupervised clustering (k=4) distinguished 239 genes that are rapidly induced, with RNAPII density peaking 4 hours after hormone addition (**Figure 1c**). This group includes known early-response ecdysone-induced genes including the hormone receptor *Hr4*, and the developmental transcription factors *br, Eip74EF*, and *Eip75B* (Stoiber *et al*., 2016). Another 272 genes are expressed pre-induction and also rapidly stimulated by ecdysone, reaching their maximum at +4 hours, after which expression decreases. This group includes the gene encoding the ecdysone hormone receptor EcR itself, consistent with ecdysone treatment enhancing its own response (Karim and Thummel, 1992)]. A third set of 474 genes are induced more slowly; this group includes the *ftz-f1, Hr3*, and *Dtg* genes, each again previously implicated in hormone response (Stoiber *et al*., 2016). Finally, a group of 256 genes are repressed after ecdysone treatment, including known repressed genes *chinmo* and *DOR*, and multiple histone genes, reflecting that cells exit the cell cycle and differentiate after hormone treatment. These clusters are consistent with the multi-level cascade of gene expression induced by ecdysone with early direct and indirect targets.

**Figure 1.**
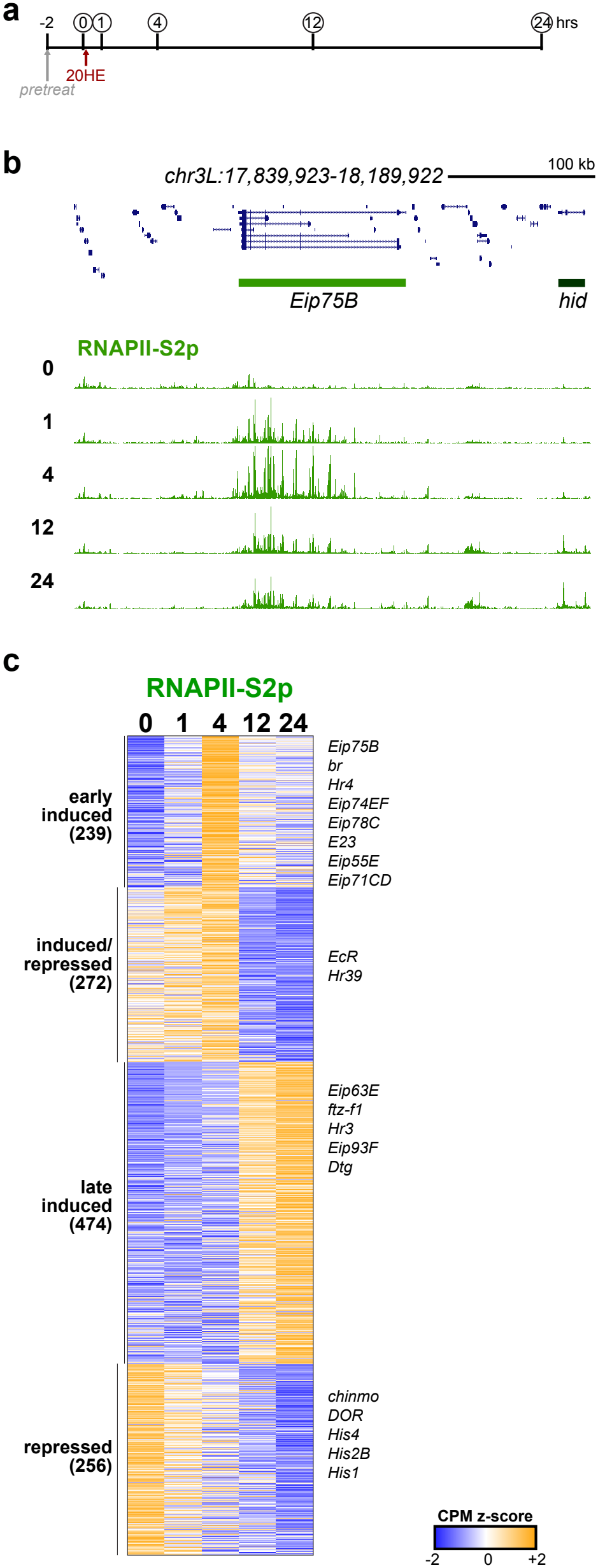
Transcriptional induction and repression in response to 20HE hormone in *Kc167* cells. (a) Schematic of treatments and timepoints. Cell culture samples were collected for chromatin profiling at the indicated times after hormone or mock addition. (b) Coverage of RNAPII-S2p signal across the early-response *Eip75B* gene. Hours after hormone addition are indicated. Transcription of *Eip75B* increases by 4 hours and then declines. Transcription across the *hid* gene is induced in later timepoints. (c) k-means clustering of 1,241 differentially-expressed genes after hormone addition, distinguishing induced and repressed genes. Selected genes for each category implicated in hormone response are indicated.

To define changes in hormone-responsive transcriptional enhancers, we profiled acetylation of histone H3 at the lysine-27 residue (H3K27ac) – a feature of active regulatory elements – during the hormone time-course. We first merged data across the time-course and called peaks with stringent empirical criteria (**Supplementary Figure 1**), defining 8,039 putative enhancers (**Supplementary Table 3**). These peaks fall in distal intergenic regions (n=1,076), introns (n=1,108), and promoter-proximal regions (≤1kb, n=5,869), as expected. We then identified hormone-responsive enhancers as peaks with statistically significant changes in pairwise comparisons across the time course, identifying 1,854 differential enhancers (**Supplementary Table 3**). The timing and magnitude of acetylation changes at putative enhancers varies across the induction time course. For example, there are 7 differential peaks apparent within the rapidly induced gene *broad* (*br*) (**Figure 2a**): a central peak of H3K27 acetylation is present before induction, and quickly gains signal after hormone addition, 3 additional peaks appear in the locus by 4 hours, and 3 additional peaks appear at 24 hours. Many of these have been previously identified by reporter assays (Shlyueva *et al*., 2014) and chromatin profiling (Uyehara and McKay, 2019). The multiplicity of these peaks suggests that the rapid induction and repression of *br* in response to hormone is controlled by the timed activation of multiple regulatory elements.

**Figure 2.**
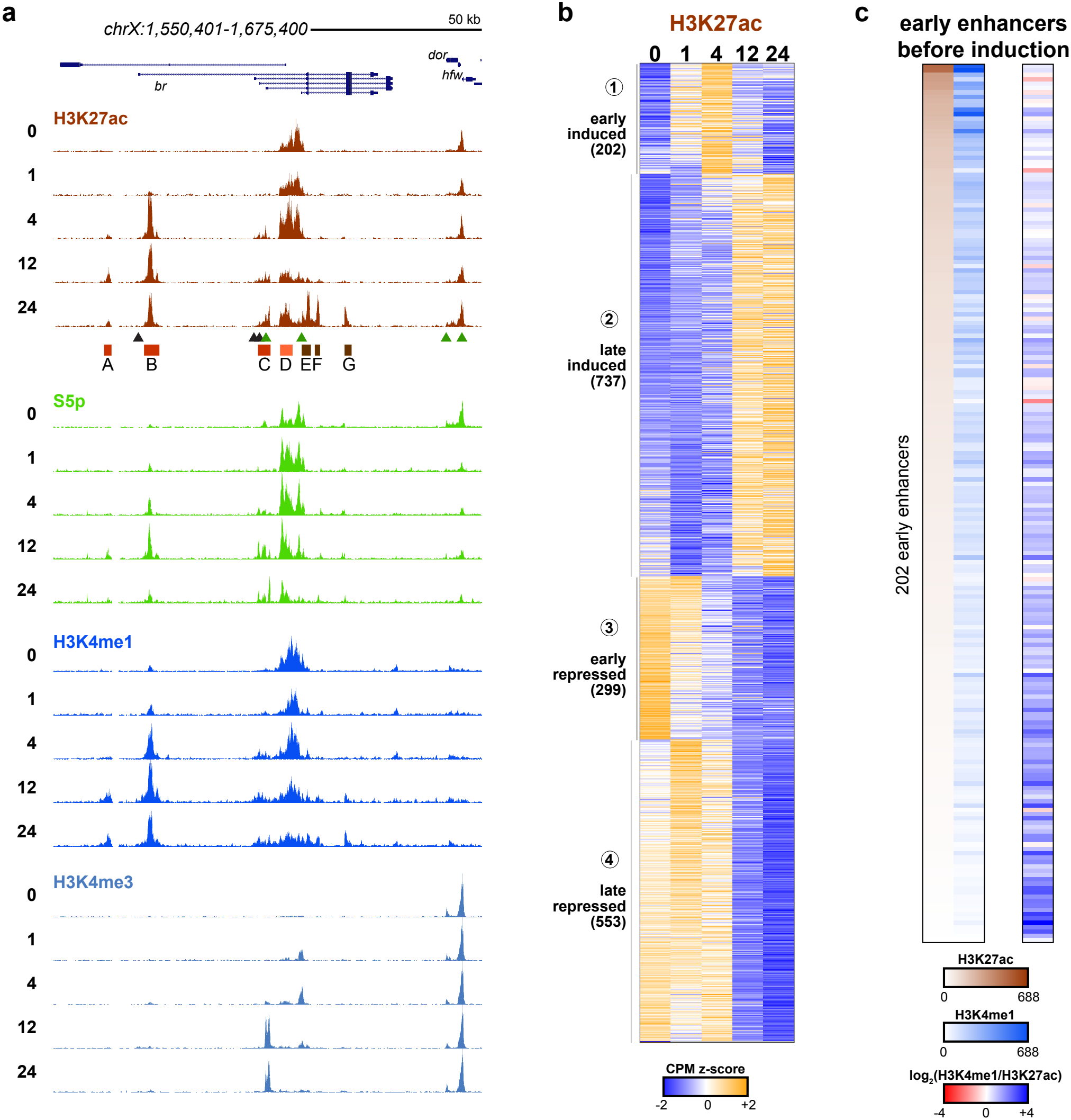
Enhancer induction and repression in response to 20HE hormone. (a) Coverage of histone marks and RNAPII-S5p signals across the early-response *broad* gene after hormone addition. Hours after hormone addition are indicated. Differential and induced peaks of the H3K27ac mark within the *br* region are indicated with letters (A-G), colored by their timing of appearance. Alternative promoters for the *br* gene and for the neighboring *dor* and *hfw* genes are indicated with triangles. Promoters marked with the H3K4me3 modification during the time-course are indicated with green triangles, and promoters lacking any H3K4me3 mark in black. (b) k-means clustering of 1,791 differential peaks of histone H3K27ac signal after hormone addition, distinguishing induced and repressed enhancers. (c) Signal for the H3K27ac and H3K4me1 marks across 202 early-response enhancers before hormone addition, and the ratio of these two histone marks. Many sites have more H3K4me1 signal than H3K27ac signal, indicating that they are primed enhancers.

To infer induced enhancer dynamics genome-wide, we used H3K27ac profiling and unsupervised clustering (k=4) and distinguished 202 rapidly induced enhancers where H3K27ac signal peaks 4 hours after hormone addition (**Figure 2b**). Although intergenic putative enhancers cannot be unambiguously assigned to target genes, 84 (41%) rapidly induced enhancers fall within rapidly induced genes identified by RNAPII-S2p gain (**Supplementary Table 3**), consistent with these enhancers driving gene expression. Another 737 candidate regions gain H3K27ac signal in the 12 and 24 hour timepoints, consistent with indirect activation during the ecdysone response cascade. Another 852 sites lose signal, indicative of enhancers that are shut off as cells differentiate. Many of the induced peaks coincide with ecdysone-responsive enhancers genetically mapped or identified by genomic screening (Bernardo *et al*., 2009, Shlyueva *et al*., 2014). Together, RNAPII-S2p profiling and H3K27ac profiling catalog the cascade of genomic responses to the ecdysone hormone.

The hormone-induced cascade of gene expression implies that hormone-responsive enhancers are activated first, followed by activation of additional enhancers to further modulate genes. In our chromatin profiling, we observed that some inducible enhancers have the H3K27ac mark before induction, while others do not (**Figure 2a**), suggesting that marked enhancers are poised for activation. We therefore profiled an additional chromatin feature associated with poised enhancers, mono-methylation of the histone H3-lysine-4 position (H3K4me1). We also profiled initiating RNA polymerase II phosphorylated at the Serine-5 position (RNAPII-S5p) using CUTAC conditions to detect both the phosphorylated polymerase and associated chromatin accessibility (Calo and Wysocka, 2013, Henikoff *et al*., 2020). Notably, at the *br* locus before induction both the D enhancer and the B enhancer show peaks of H3K4me1 mark (**Figure 2a**). This implies that both sites are primed hormone-responsive elements, even though only the D enhancer is marked with H3K27ac at this timepoint. These enhancers are also marked with the RNAPII-S5p epitope, and so they are accessible sites in pre-induction cells. In contrast, the other induced enhancers in the *br* locus (A, C, E, F, G) are not marked in pre-induction cells, but active histone marks and RNAPII-S5p signals appear *de novo* roughly together after hormone addition.

To more thoroughly distinguish primed enhancers from *de novo* ones, we calculated the ratio of coverage for the H3K4me1 mark and the H3K27ac mark at each early-induced hormone-responsive enhancer (**Figure 2c**). 86% (177/202) of these sites have more coverage of the H3K4me1 mark than of the H3K27ac mark. This implies that many of these early-inducible enhancers are primed with occupying transcription factors ready to respond to hormone.

### An improved CUT&Tag protocol for transcription factor profiling

To define direct targets of ecdysone, we wished to map binding of EcR during hormone response. CUT&Tag has been extensively used for profiling histone modifications and RNAPII, but less often for transcription factors. Although some transcription factors have been successfully mapped using CUT&Tag, it remains unclear if factors are more difficult to map because of their weak binding to chromatin, their low abundance, or because of buffer conditions (Hunold *et al*., 2025, Fu *et al*., 2024, Bartosovic, Kabbe and Castelo-Branco, 2021). Indeed, we first profiled cells 1 hour after hormone addition with an anti-EcR antibody (Ag10.2 (Talbot, Swyryd and Hogness, 1993)) by standard CUT&Tag, but yields were low and non-specific across the genome (**Supplementary Figure 2a,b**). We instead adopted conditions developed for single-cell CUT&Tag profiling of chromatin modifications (Janssens *et al*., 2024). These modifications include light fixation of cells to magnetic beads and enhanced tagmentation in a low-salt buffer. For EcR, enhanced tagmentation had only marginal improvement on CUT&Tag profiling, but fixation combined with enhanced tagmentation dramatically increased the yield of EcR profiling reactions, and sites that are distinct from generally active regions appear across the genome (**Figure 3a, Supplementary Figure 2a,b**). Having defined stringent profiling conditions, we called signal peaks by stringent empirical criteria using ranked signal to identify the inflection of the distribution, and identify 677 sites with high confidence (**Supplementary Table 4**).

**Figure 3.**
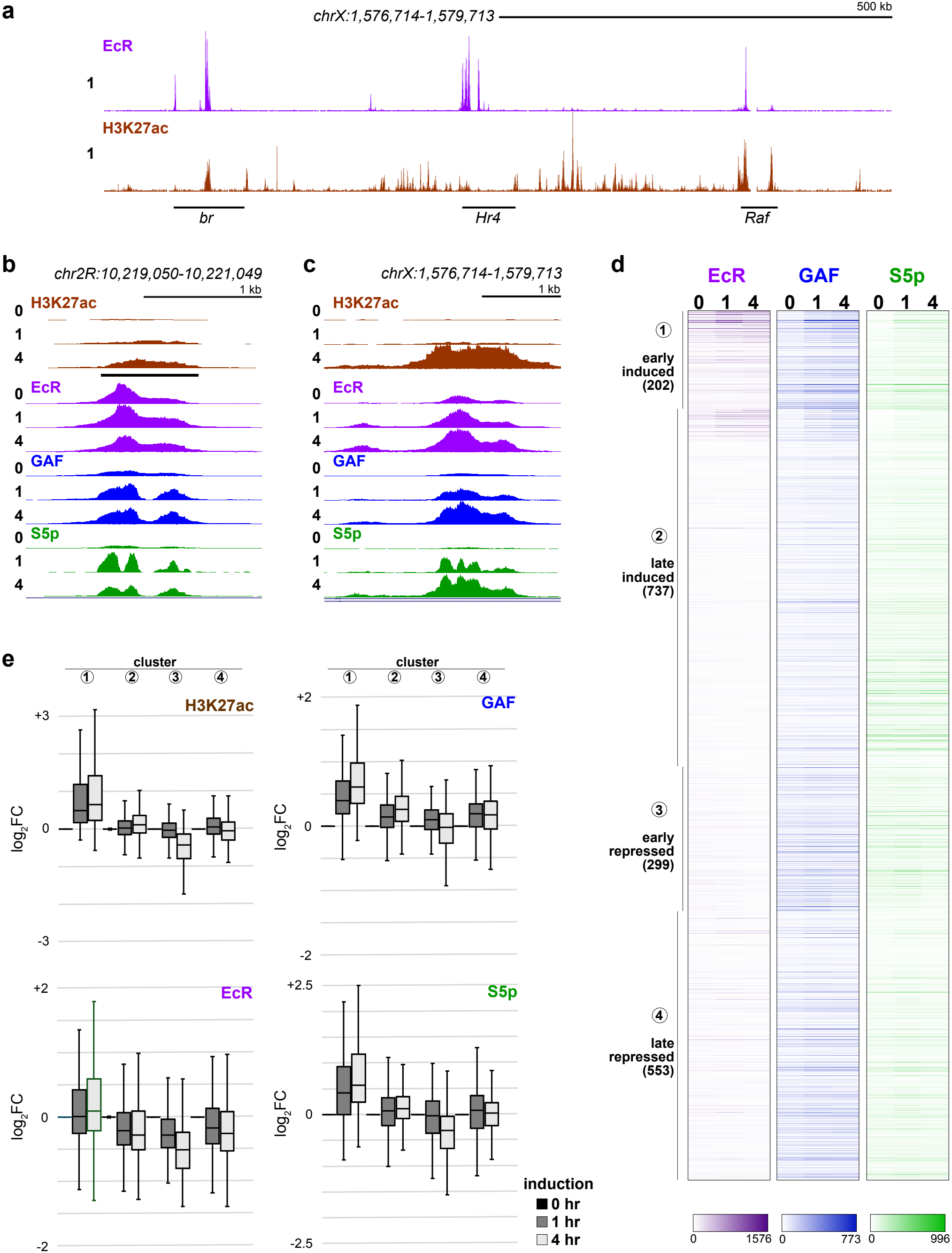
Enrichment of transcription factors and RNA polymerase II at hormone-responsive enhancers. (a) Browser tracks of EcR and H3K27ac signals across 1 Mb of the Drosophila genome. Genes in three regions of EcR signal are marked; transcription of each of these genes is induced early after hormone addition. EcR signal corresponds to some sites of H3K27ac signal, but is distinct. (b) Example of constitutive EcR binding at an early-response enhancer. Hours after hormone addition are indicated. Signals for H3K27ac, GAF, and RNAPII-S5p increase after hormone addition. (c) Example of induced EcR binding at a late-induced enhancer. Hours after hormone addition are indicated. Signals for H3K27ac, GAF, and RNAPII-S5p also increase after hormone addition. (d) Signal for EcR, GAF, and RNAPII-S5p across hormone-responsive enhancers. Hours after hormone addition are indicated. EcR signal is enriched in many early-induced and some late-induced enhancers. GAF and RNAPII-S5p signal is present in all categories. (e) Change in signal for each enhancer category in the first 4 hours after hormone addition. H3K27ac signal increases in early-induced (cluster 1) enhancers, while other clusters do not change in this time frame. GAF and RNAPII-S5p signals are also dramatically induced at cluster 1 enhancers, while EcR signal shows no average change.

We compared published ATAC profiling of Kc167 cells (Albig *et al*., 2019) and IgG profiling to confirm that signal across these peaks was not proportional to accessibility, implying that signal is specific (**Supplementary Figure 2c,d**). To further validate transcription factor profiling by CUT&Tag, we tested 2 additional independent antibodies to the EcR protein. Both of these antibodies (AD4.4 and DDA2.7 (Talbot, Swyryd and Hogness, 1993)) gave highly similar genomic profiles to that using the Ag10.2 antibody (**Supplementary Figure 2e**). Finally, as a definitive test, we profiled EcR in L57-3-11 cells, a Kc167 derivative with a targeted disruption of the *EcR* locus that eliminates 90% of EcR protein (Cherbas and Cherbas, 1997). Genomic EcR signal is dramatically reduced in these mutant cells (**Supplementary Figure 2e**), and remaining signal we attribute to the residual EcR-A isoform that is produced in this genotype (Hu, Cherbas and Cherbas, 2003).

### Factor binding at primed and induced enhancers

The transcriptional response to ecdysone hormone involves both positive and negative feedback mediated by activated Ecdysone Receptor (EcR), induced transcription factors, and other constitutively expressed factors (Uyehara and McKay, 2019). EcR binds to many of its target regulatory elements without hormone and activates them when complexed with hormone (Mazina *et al*., 2020, Uyehara, Leatham-Jensen and McKay, 2022). We therefore profiled EcR in the first 4 hours after hormone addition. At some early-inducible enhancers EcR is present before hormone addition, and is maintained after induction (**Figure 3b**), while at other sites some EcR is present and increases after induction (**Figure 3c**). Both of these sites accumulate the H3K27ac mark after hormone addition, implying that they are activated enhancers. Across hormone-responsive enhancers, EcR signal is enriched at 50% (101/202) of early-inducible enhancers before induction, and at another 50 late-inducible enhancers (**Figure 3d**). In contrast, most late-inducible and repressed enhancers lack EcR binding. These results suggest that many of the early-inducible enhancers are direct targets of hormone through activation of pre-bound EcR.

To further explore the composition of hormone-responsive enhancers, we mapped binding of the constitutive transcription factor GAF, which has been identified as colocalizing and copurifying with EcR and involved in hormone response (Gutierrez-Perez *et al*., 2019, Mazina *et al*., 2020). In contrast to EcR, GAF is broadly enriched at many enhancers across the genome (**Supplementary Figure 3a**) and at enhancers in all four hormone-responsive groups (**Figure 3d**). Low levels of GAF signal are present at enhancers before induction, and then accumulate after hormone addition (**Figure 3b,c**). Similarly, RNAPII-S5p signal is broadly present, and also increases at induced enhancers after hormone addition (**Figure 3b,c**). To quantify changes in chromatin features, we plotted the fold-change in signals across 4 hours after hormone addition (**Figure 3e**). In this timeframe, there is no average change in EcR signal at early-induced enhancers, but clear gains in H3K27ac, GAF, and RNAPII-S5p signals after induction. Thus, direct target enhancers of ecdysone hormone are typically primed with bound EcR, and hormone binding appears to stimulate binding of other transcription factors and enhancer activation.

### EcR and chromatin remodeling are required for hormone-responsive enhancer activation

We tested what chromatin features of enhancers require the EcR transcription factor using the L57-3-11 cell line where the *EcR* gene is disrupted. Hormone addition to cultures of this cell line does not induce reporter constructs (Hu, Cherbas and Cherbas, 2003), and early-inducible enhancers lack EcR signal (**Figure 4a**), and do not accumulate the H3K27ac mark after hormone addition (**Figure 4b**). However, even though these enhancers lack the EcR factor, their pre-induction accessibility, GAF binding, and H3K27ac signal are unchanged (**Figure 4c**). Quantitatively there is no stimulation of histone acetylation or chromatin accessibility upon hormone addition to the L57-3-11 cell line, but GAF binding does moderately increase (**Figure 4d**). Thus, while full activation of early-inducible enhancers relies on bound EcR, some factor changes do occur, presumably through hormone binding of atypical hormone receptors (Costantino *et al*., 2008).

**Figure 4.**
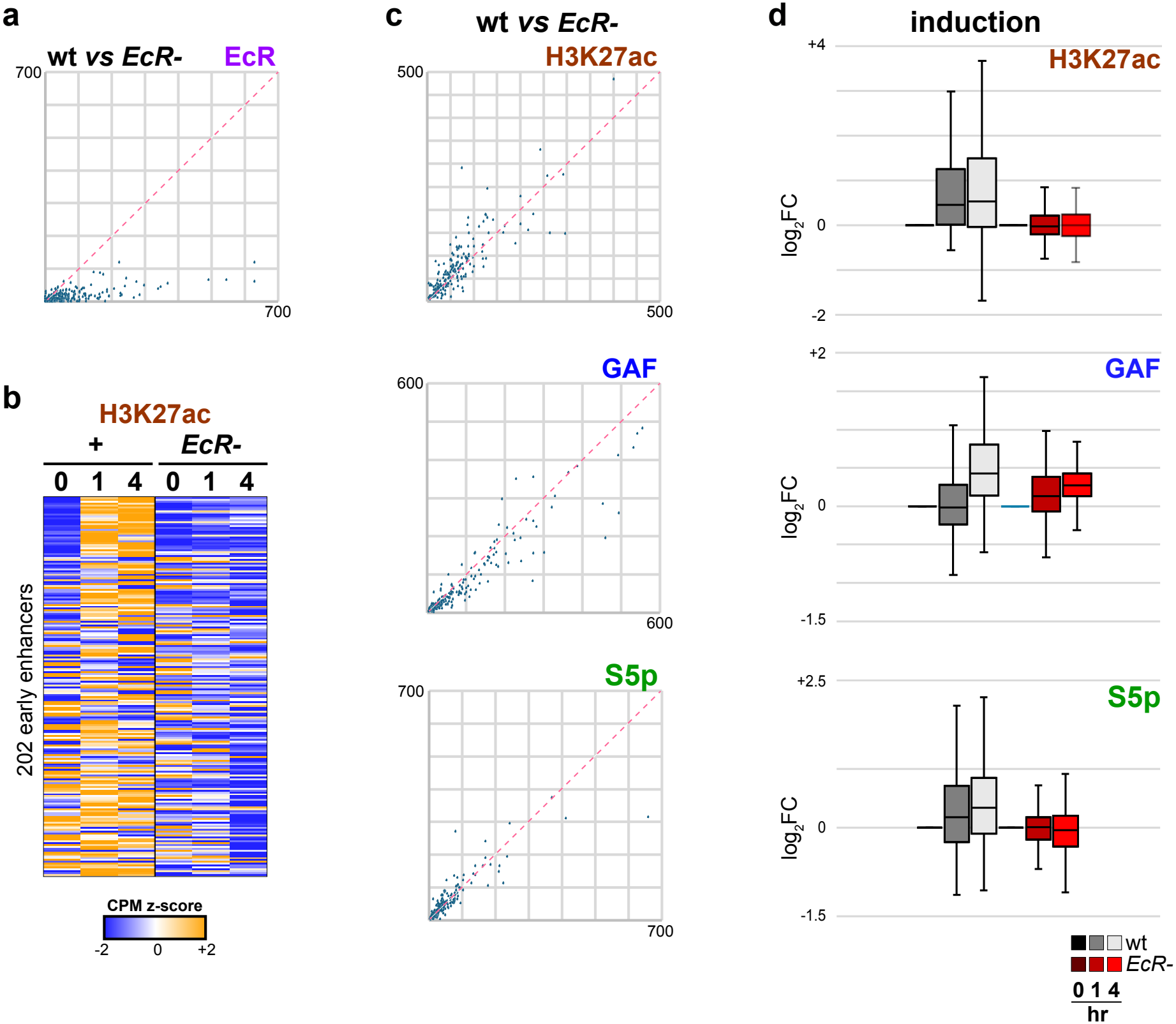
EcR-dependent features of hormone-response enhancers. (a) Scatterplot of EcR profiling signal across early-response enhancers between Kc167 cells and EcR-deficient (*EcR-*) L57-3-11 cells. (b) H3K27ac signal across early-response enhancers in Kc167 cells (+) and in *EcR-* L57-3-11 cells. Hours after hormone addition are indicated. (c) Scatterplots of signal for chromatin factors across early-response enhancers before hormone addition in Kc167 cells and in *EcR-* L57-3-11 cells. Pre-induction chromatin features do not depend on the EcR factor. (d) Quantitative changes for chromatin factors across early-response enhancers in Kc167 cells and *EcR-* L57-3-11 cells. H3K27ac and RNAPII-S5p signal increases in Kc167 cells – but not in L57-3-11 cells – after hormone addition. GAF signal increases in both cell lines after hormone addition.

Chromatin accessibility of primed enhancers can be maintained by bound transcription factors or by localized chromatin remodeling complexes (Calo and Wysocka, 2013). We therefore mapped the chromatin distributions of the Brahma Associated Factor (BAF), an abundant chromatin remodeler complex in Drosophila that has been genetically implicated in hormone response (Zraly, Middleton and Dingwall, 2006). We used antibodies to the essential BAP111 and Moira subunits of BAF, and identified thousands of peaks across the Drosophila genome, many of which coincide with active promoters and enhancers (**Supplementary Table 5, Supplementary Figure 3b**), as expected from profiling of the homologous chromatin remodeler in mammalian cells (Ren *et al*., 2024), (Brahma and Henikoff, 2024). Consistent with this widespread distribution, BAF is found at many enhancers in all four hormone-responsive groups, and highest in the categories that are active in these first four hours (**Figure 5a**). Upon hormone addition BAF does accumulate at early-induced enhancers (**Figure 5b**), consistent with the induced accessibility of these sites (**Figure 3e**). This accumulation is abolished in the L57-3-11 cell line (**Figure 5c**). There is a moderate decrease in BAF binding at early enhancers before induction in the EcR-deficient cell line (**Figure 5d**), consistent with a relatively minor role for EcR in stimulating chromatin remodeling of these sites. These results imply that early-inducible enhancers are targets of chromatin remodeling before induction for enhancer priming.

**Figure 5.**
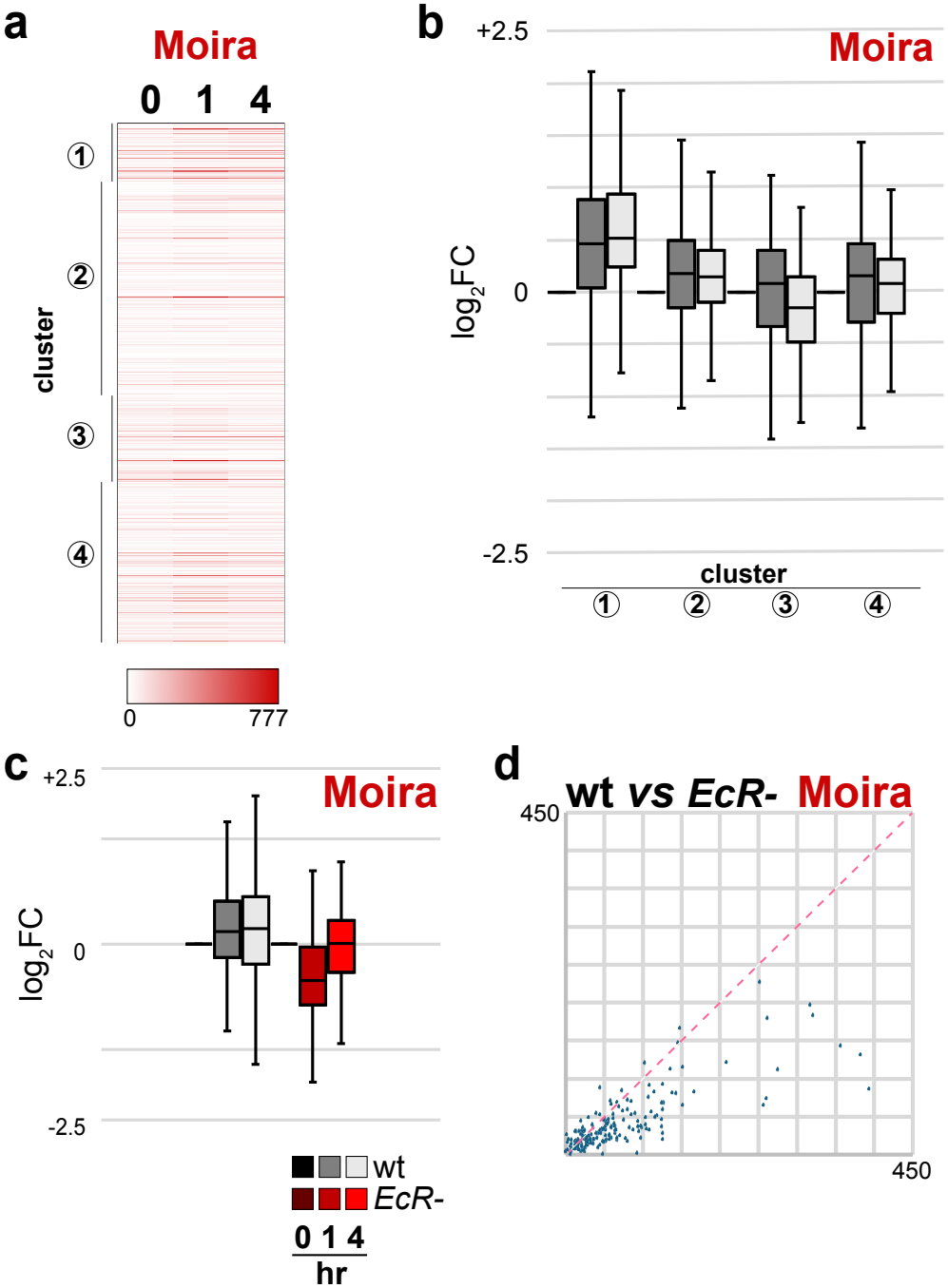
Binding of the BAF chromatin remodeler increases at induced enhancers after hormone addition. (a)Signal for the BAF subunit Moira across hormone-responsive enhancers. Hours after hormone addition are indicated. BAF signal is high in enhancer categories 1 (early induced), 3 (early repressed), and 4 (late repressed), and relatively low in enhancer category 2 (late induced). (b) Change in signal for each enhancer category in the first 4 hours after hormone addition. BAF signal increases in early-induced (cluster 1) enhancers, while other clusters do not change in this time frame. (c) Quantitative changes for chromatin factors across early-response enhancers in Kc167 cells and *EcR-* L57-3-11 cells. BAF signal increases in Kc167 cells but not in L57-3-11 cells after hormone addition. (d) Scatterplots of BAF signal across early-response enhancers before hormone addition in Kc167 cells and in *EcR-* L57-3-11 cells. Pre-induction BAF signal does not depend on the EcR factor.

To directly test the importance of chromatin remodeling for hormone-responsive enhancers, we pretreated Kc167 cells with BRM014, a small-molecule inhibitor of BAF remodeling activity (Iurlaro *et al*., 2021). A 2-hour pretreatment of Kc167 cells with BRM014 reduces BAF signal across promoters and enhancers (**Figure 6a**), consistent with this drug’s effects in mammalian cells (Schick *et al*., 2021, Iurlaro *et al*., 2021, Basurto-Cayuela *et al*., 2024). BRM014 pretreatment before hormone addition blocks both the morphological differentiation of Kc167 cells (**Supplementary Figure 4c**) and the stimulation of the H3K27ac mark across early-inducible enhancers (**Figure 6b**). Thus, chromatin remodeling of enhancers by BAF is necessary for the transcriptional response to ecdysone.

**Figure 6.**
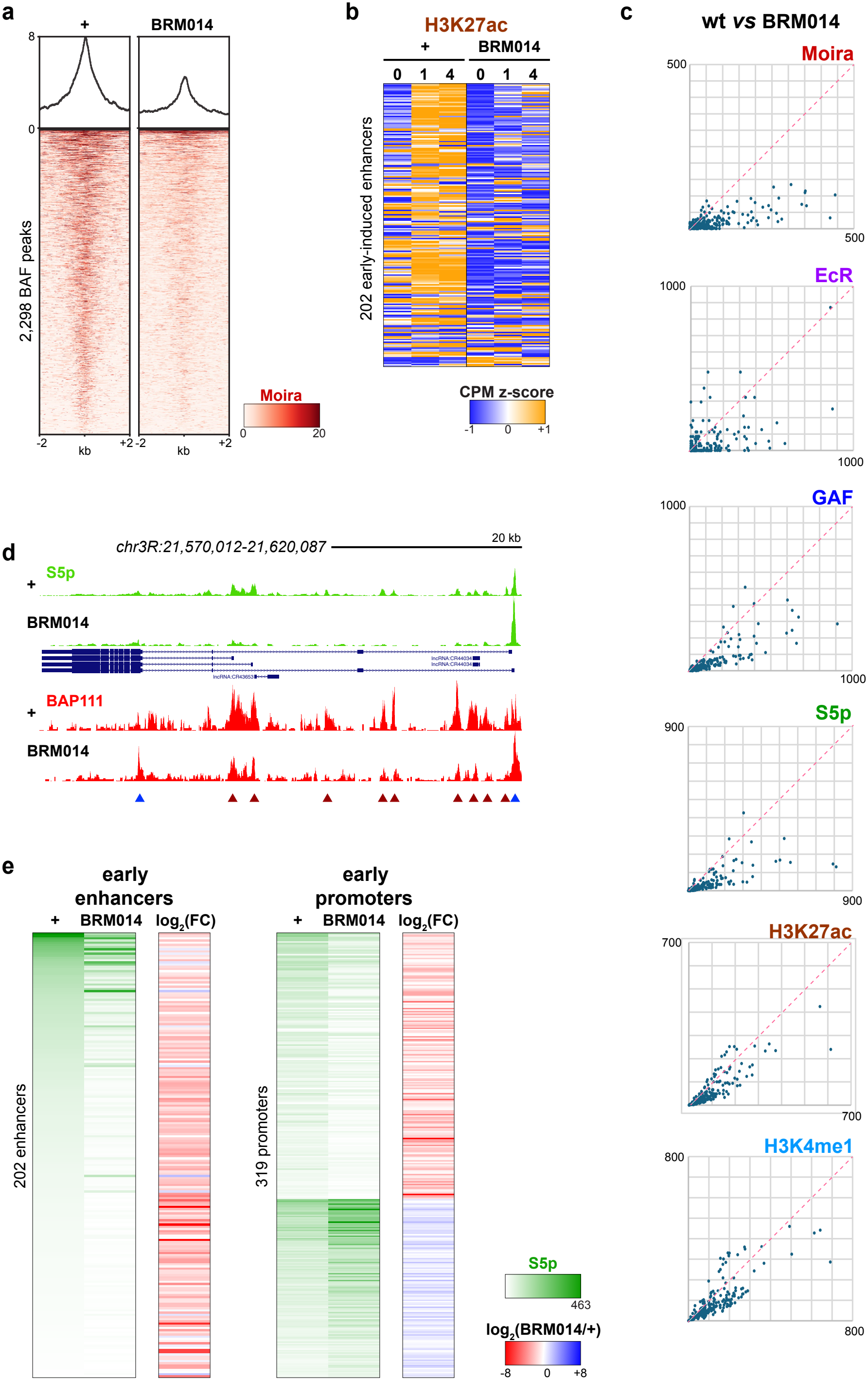
Chromatin features of early-induced enhancers depend on chromatin remodeling. (a) Signal for the BAF Moira subunit at BAF peaks in Kc167 cells. BAF binding is widespread across these called peaks in normal cells (+), and signal is dramatically reduced after pretreatment with the BAF inhibitor BRM014. (b) H3K27ac profiling signal across early-response enhancers in normal (+) and in BRM014-treated cells. Hours after 20HE addition are indicated. H3K27ac signal accumulates in normal cells after hormone addition, but is attenuated in cells with BRM014 pretreatment. (c) Scatterplots of signal for chromatin factors across early-response enhancers in normal and BRM014-pretreated cells without hormone addition. Signal for the BAF subunit Moira, for transcription factors, and for RNAPII-S5p are reduced in BRM014-pretreated cells, while signals for histone modifications are less affected. (d) Examples of RNAPII-S5p peaks and BAF peaks across the hormone-responsive *InR* gene in normal cells (+) and in BRM014-pretreated cells. Red arrowheads mark noticeable BAF peaks in normal cells that are reduced after BRM014 pretreatment; these sites also lose RNAPII-S5p signal. Blue arrowheads mark peaks that gain BAF signal after BRM014 pretreatment, including a site at the *InR* promoter where RNAPII-S5p signal also increases. (e) RNAPII-S5p signal at early-induced enhancers and promoters in normal (+) and BRM014-pretreated cells. Enhancers predominantly lose RNAPII-S5p signal with BRM014 pretreatment. k-means clustering distinguishes 191 promoters where RNAPII-S5p signal decreases after BRM014 pretreatment and 128 promoters where RNAPII-S5p signal increases after pretreatment.

We examined if chromatin features of early-inducible enhancers persist when BAF chromatin remodeling is inhibited (**Figure 6c**). Strikingly, binding of the EcR and GAF transcription factors are both reduced upon BRM014 treatment, as is RNAPII-S5p signal and chromatin accessibility. Thus, binding of these factors to primed enhancers depends on ongoing chromatin remodeling. We note that histone modifications at these sites are largely unaffected (**Figure 6c**), which may be due to the persistence of modified nucleosomes over the short time of BRM014 pretreatment.

BRM014 is a general inhibitor of BAF complexes. Across the genome, the short BRM014 treatment used here reduces chromatin accessibility at enhancers, while that of promoters is largely unaffected (**Supplementary Figure 4c**). This is consistent with the larger effect of BRM014 on enhancers in mammalian cells (Basurto-Cayuela *et al*., 2024). However, inspection of browser tracks in treated Drosophila cells suggest that the effects of this small molecule are more complex. For example, BAF signal is enriched at multiple enhancer sites around the hormone-responsive *InR* gene, and both BAF signal and chromatin accessibility are reduced upon BRM014 pretreatment (**Figure 6d**). But two other sites gain BAF signal, including one of the *InR* promoters; and this promoter also gains accessibility. To more thoroughly examine changes at hormone-responsive elements, we quantified BRM014-dependent changes at early-inducible enhancers and early-inducible promoters. Overall, early-inducible enhancers lose BAF signal and chromatin accessibility (**Figure 6e**), as do enhancers genome-wide (**Supplementary Figure 4d**). However, two groups of early-inducible promoters are apparent: first, 60% (191/319) active promoters lose accessibility after BRM014 pretreatment. Unlike most Drosophila promoters, accessibility at these early-inducible promoters appears to be BAF-dependent, suggesting that they contain promoter-proximal developmental enhancers. Genome-wide, 2,110 (9.6% of 21,930) promoters lose accessibility upon BRM014 treatment, suggesting that these too are proximal enhancers (**Supplementary Table 6**). Secondly, 40% (128/319) of early-inducible promoters actually gain chromatin accessibility (**Figure 6e**). Genome-wide, we identify 585 (2.7% of 21,930) promoters that gain accessibility. While some of these gains may be due to phenotypic changes caused by drug treatment, others such as the *InR* promoter and the *Hsp70* promoters (**Supplementary Figure 4e**) are sites that retain BAF signal, suggesting that this complex continues to remodel chromatin in BRM014-treated cells at some sites.

## Discussion

In this study, we used chromatin profiling to quantitatively map regulated enhancers and genes after ecdysone hormone addition. We distinguished hundreds of enhancers that appear to be direct targets of the EcR hormone receptor and identified many of these as primed enhancers. These early-inducible enhancers are predominantly sites of accessible chromatin, factor binding, and chromatin remodeling, where these features are interdependent, presumably for rapid response to signaling. The immediate response to hormone involves both the stimulation of these primed enhancers and the activation of *de novo* enhancers, with increased factor binding, remodeling, and chromatin accessibility at both kinds of enhancers. EcR has been described as an “opportunistic” transcription factor, in that it binds at regulatory elements already made accessible by other transcription factors (Uyehara, Leatham-Jensen and McKay, 2022). This dependence on combinatorial transcription factor binding has been proposed to be necessary for programming tissue-specific sets of EcR binding sites which lead to tissue-specific responses to hormone. Other models for hormone-responsive regulatory networks have a similar primed architecture. For example, the glucocorticoid nuclear receptor (GR) binds cortisol and then translocates to the nucleus where it binds at its target enhancers, and these enhancers are predominantly accessible before hormone arrives (Biddie *et al*., 2011). Pre-induction accessibility of GR-stimulated enhancers is mediated by BAF chromatin remodelers (Hoffman *et al*., 2018) and coactivator transcription factors, where these factors are interdependent to maintain accessibility. This interdependence also accounts for the appearance of new nuclear receptor binding sites in the hours after hormone addition, as new activator binding and chromatin remodeling creates new accessible sites, exposing EcR binding DNA sequences.

Using the BRM014 small-molecule inhibitor of BAF-mediated chromatin remodeling, we found that most early-inducible enhancers are direct targets of the EcR receptor and rely on ongoing chromatin remodeling for accessibility and for coactivator binding. The majority of early-inducible promoters are similarly dependent on BAF, and this dependence is atypical for promoters in the Drosophila genome. This suggests that the architecture of these inducible promoters is more like developmentally regulated enhancers that happen to be in close proximity to a gene promoter.

In flies, most promoters are resistant to short BRM014 treatment, while in mammalian cells promoters are only transiently sensitive, and recover through the action of other redundant chromatin remodelers such as the INO80-containing TIP60 complex (Martin *et al*., 2023). The resistance of most Drosophila promoters may be that they predominantly rely on ISWI and INO80 chromatin remodelers (Hendy *et al*., 2022), even when BAF localizes to those promoters. Alternatively, the binding of insulator transcription factors like CTCF have been implicated in resistance to BRM014 (Iurlaro *et al*., 2021), and a similar insulator protein (CP190) binds to many promoters in the Drosophila genome (Bartkuhn *et al*., 2009), including some hormone-responsive gene promoters before induction (Krasnov *et al*., 2023). The effects of BRM014 treatment thus depend on the type and presumably localized factors at different promoters. Our observation of a few hundred promoters where BAF and chromatin accessibility is increased emphasize this specificity. While the BRM014 small molecule inhibits BAF ATPase activity and reduces chromatin binding of the remodeling complex (Schick *et al*., 2021), previous work has suggested that enhancer-bound canonical BAF complexes may be more sensitive than promoter-bound PBAF complexes (Basurto-Cayuela *et al*., 2024). The unique subunits of PBAF interact with acetylated histone tails and with general transcription factors, mediating response to developmental enhancers (Shidlovskii *et al*., 2021).

BAF is important for 3D contacts between developmentally regulated enhancers and target promoters (Bonilla *et al*., 2025). This may be due to a requirement for ongoing remodeling to maintain factor binding at enhancers and at many promoters, although some target promoters may be made accessible by other remodelers and factors. Recent single-molecule work has shown that target promoters are maintained in an accessible state, while accessibility of some enhancers is more transient, and productive transcription only occurs when those enhancers are accessible (Tullius, Borjigin and Levine, 2025). Like many developmental systems, 3D loops between ecdysone-responsive enhancers and genes have been implicated in the response to hormone (Mazina *et al*., 2020), (Pascual-Garcia *et al*., 2017), underlining the dynamic nature of primed regulatory elements before stimulation.

## Methods

### Cell culture and treatments

Kc167 cells were grown in SFX media and *EcR* mutant L57-3-11 cells (Cherbas and Cherbas, 1997) were grown in CCM3 media at 25°C. Cells were grown in T25 flasks, and counted using a ViCell Cell Counter immediately before treatments. Cultures at a density of 2-4×10^6^ cells/mL were used in all experiments. For BRM014 pretreatments, 10 mM stock solution (Med-Chem Express HY-119374) was added to cultures for a 10 µM final concentration for 2 hours before adding hormone. For ecdysone hormone inductions, 2 mg/mL 20-hydroxyecdysone (20HE, Sigma H5142) dissolved in 95% ethanol was added to cells for a final concentration of 2 µg/mL. Duplicate 50,000 cell samples were collected at 0, 1, 4, 12, and 24 hour timepoints, and processed for CUT&Tag profiling.

### CUT&Tag and variations

Chromatin profiling was performed as described (Kaya-Okur *et al*., 2019) with modifications. For each sample, culture volumes with 50,000 cells were added to 2 µL BioMagPlus concanavalin A bead slurry (Polysciences 86057) with 18 µL bead binding buffer (20 mM HEPES pH7.9, 10 mM KCl, 1 mM CaCl_2_, 1 mM MNCl_2_) and incubated for 5 minutes for binding. All samples were then processed with magnetic handling through procedures. In some cases samples were incubated with 0.1% formaldehyde in water at room temperature for 1 minute, or with 1% formaldehyde in water at room temperature for 10 minutes before primary antibody incubation. Primary antibodies to chromatin proteins and histone modifications and secondary antibodies are listed in the *Key Resources Table*, and were used at a 1:100 dilution in A+ buffer (10 mL 20 mM HEPES pH7.5, 150 mM NaCl, 0.05% tritonX-100, 0.5 mM spermidine, 2 mM EDTA, 0.12% BSA, Roche c0mplete EDTA-free protease inhibitor). pAGTn5 with generic adapters (Epicypher Inc, #15-1117) or with barcoded adaptors (custom order, Epicypher Inc) was used at a 1:20 dilution in 300W+ buffer (20 mM HEPES pH 7.5, 300 mM NaCl, 0.05% tritonX-100, 0.5 mM spermidine, Roche c0mplete EDTA-free protease inhibitor), and samples were then washed once with 300W+ buffer to remove excess pAGTn5. Tagmentation was performed with 300Mg+ buffer (20 mM HEPES pH 7.5, 300 mM NaCl, 10 mM MgCl_2_, 0.05% tritonX-100, 0.5 mM spermidine, Roche c0mplete EDTA-free protease inhibitor) for CUT&Tag, or with CUTAC-DMF buffer (10 mM TAPS pH8.5, 10 mM MgCl_2_, 20% N,N-dimethylformamide) for CUTAC. All samples were released and quenched before 14 cycles of PCR library enrichment. Pooled libraries were sequenced for dual-index PE50 reads on NextSeq 2000 or NovaSeq X Plus (Illumina) machines in the FHCC Genomics Services core.

### Bioinformatics

*Alignment:* Paired-end reads were mapped to the dm6 Drosophila genome assembly using Bowtie2 using the following parameters: --end-to-end --very-sensitive --no-mixed --no-discordant -q --phred33 -I 10 -X 1000. Summaries of sequenced samples are provided in **Supplementary Table 1**. We used annotation lists for genes and promoters derived from FlyBase r6.31 genome assembly (https://flybase.org/genomes/Drosophila_melanogaster/dmel_r6.31_FB2019_06/). *Peak calling:* For annotation of H3K27ac-marked putative enhancers including induced, repressed, and constitutive enhancers, we merged .bam files for replicate data across 5 timepoints before and after 20HE addition (BT2774, BT2782, BT2730, BT2731, BT2742, BT2750, BT2762, BT2763, BT2714, BT2715) and called peaks using MACS2 bgpkcaller (settings: no control file, paired-end .bam, 1.2×10^8^ bp dm6 genome size, ignore build model, peak detection by q-value <10^−5^ FDR cutoff). Peaks mapping to the mitochondrial genome or to *chromosome Y* were removed before further analysis, retaining 9,321 sites. These putative enhancer peaks are listed in **Supplementary Table 3**. For annotation of EcR binding sites, we called peaks on the BT3112 sample using MACS2 bgpkcaller (settings: no control file, paired-end .bam, 1.2×10^8^ bp dm6 genome size, ignore build model, peak detection by q-value <10^−30^ FDR cutoff). Peaks were rank-ordered by q-value, and the top 1,000 peaks were selected by the knee of the plot (rank versus q-value) as conservative high-confidence peaks. Peaks mapping to the mitochondrial genome or to *chromosome Y* were removed before further analysis, retaining 667 sites listed in **Supplementary Table 4**. For annotation of GAF binding sites, we called peaks on the BT3169 sample using MACS2 bgpkcaller (settings: no control file, paired-end .bam, 1.2×10^8^ bp dm6 genome size, ignore build model, peak detection by q-value <10^−30^ FDR cutoff), providing 7,666 sites listed in **Supplementary Table 5**. For annotation of BAF binding sites, we called peaks on the BT3123 sample profiling BAP111 using MACS2 bgpkcaller (settings: no control file, paired-end .bam, 1.2×10^8^ bp dm6 genome size, ignore build model, peak detection by q-value <10^−5^ FDR cutoff). Peaks were rank-ordered by q-value, and the top 3,000 peaks were selected by the knee of the plot (rank versus q-value) as conservative high-confidence peaks listed in **Supplementary Table 6**.

*Score tables:* For quantifying chromatin features we used the subreads/feature_counts package (Liao, Smyth and Shi, 2014) to count fragment alignments across annotation lists. Since many genes overlap in the Drosophila genome, we used the -o option in feature_counts so that every gene gets a count. Since most genes are eliminated in later differential analysis, most overcounts do not affect interpretation. For heatmap displays we scaled feature counts by the total number of mapped fragments to give Counts per Million reads (CPM) and added a small value (0.1) as a pseudocount. These values are provided in **Supplementary Tables**.

*Differential analysis and k-means clustering:* For time-course differential analysis, we used voom/limma normalization implemented in the degust server (DOI: 10.5281/zenodo.3501067, https://degust.erc.monash.edu/) to perform all pairwise comparisons between timepoints, using ranked F-statistics to correct for multiple hypothesis testing without count cutoffs or fold-change cutoffs. We chose a threshold alpha by ranking features by their F-statistic in a half-log plot and choosing alpha as the knee of that distribution, typically 10^−4^ – 10^−7^. We then used k-means clustering to distinguish patterns of change across time-courses and treatments. We compared clustering with k=3, 4, 5, and 6 to visually identify stable clusterings. Score heatmaps were prepared using the Morpheus server (https://software.broadinstitute.org/morpheus). Boxplots and scatterplots were prepared using MS Excel (v16.113.4).

*Genomic display:* Files of aligned reads were converted to genome coverage with bedtools/bamcoverage (Quinlan and Hall, 2010) and displayed in the UCSC genome browser (Kent *et al*., 2002). Selected regions were exported as PDFs. For signal heatmaps, .bigwig files were summarized with deeptools/computematrix and /plotheatmap and exported as PDFs.

## Figure preparation

All figures were formatted with Adobe Illustrator (v30.6).

## Data availability

Sequencing data have been deposited in GEO.

## Acknowledgements

We thank Peter Verrijzer (Erasmus MC, Rotterdam NetherLands) for antibodies to Drosophila BAF subunits, and Giacomo Cavalli (IGH, Montpellier France) for antibody to Drosophila GAF. Anti-EcR antibodies were obtained from the Developmental Studies Hybridoma Bank, created by the NICHD of the NIH and maintained at The University of Iowa, Department of Biology, Iowa City IA 52242. The Kc *EcR*-deficient L57-3-11 cell line was obtained from the Drosophila Genomics Resource Center (NIH Grant 2P40OD010949) at Indiana University, Bloomington IN 47405-7005.

## Author contributions

This study was conceived by CD and KA. CD, BT, and KA performed the experiments. CD, BT, and KA performed data analysis. CD, KA, and SH wrote and edited the manuscript. All authors approved the manuscript.

---

**Supplementary Table 1. Samples and sequencing statistics.**

**Supplementary Table 2. RNAPII-S2p counts and DE statistics for genes.**

**Supplementary Table 3. H3K27ac peak calls, counts, and DE statistics for enhancers.**

**Supplementary Table 4. EcR peak calls.**

**Supplementary Table 5. GAF peak calls.**

**Supplementary Table 6. BAF peak calls.**

**Supplementary Figure 1.**
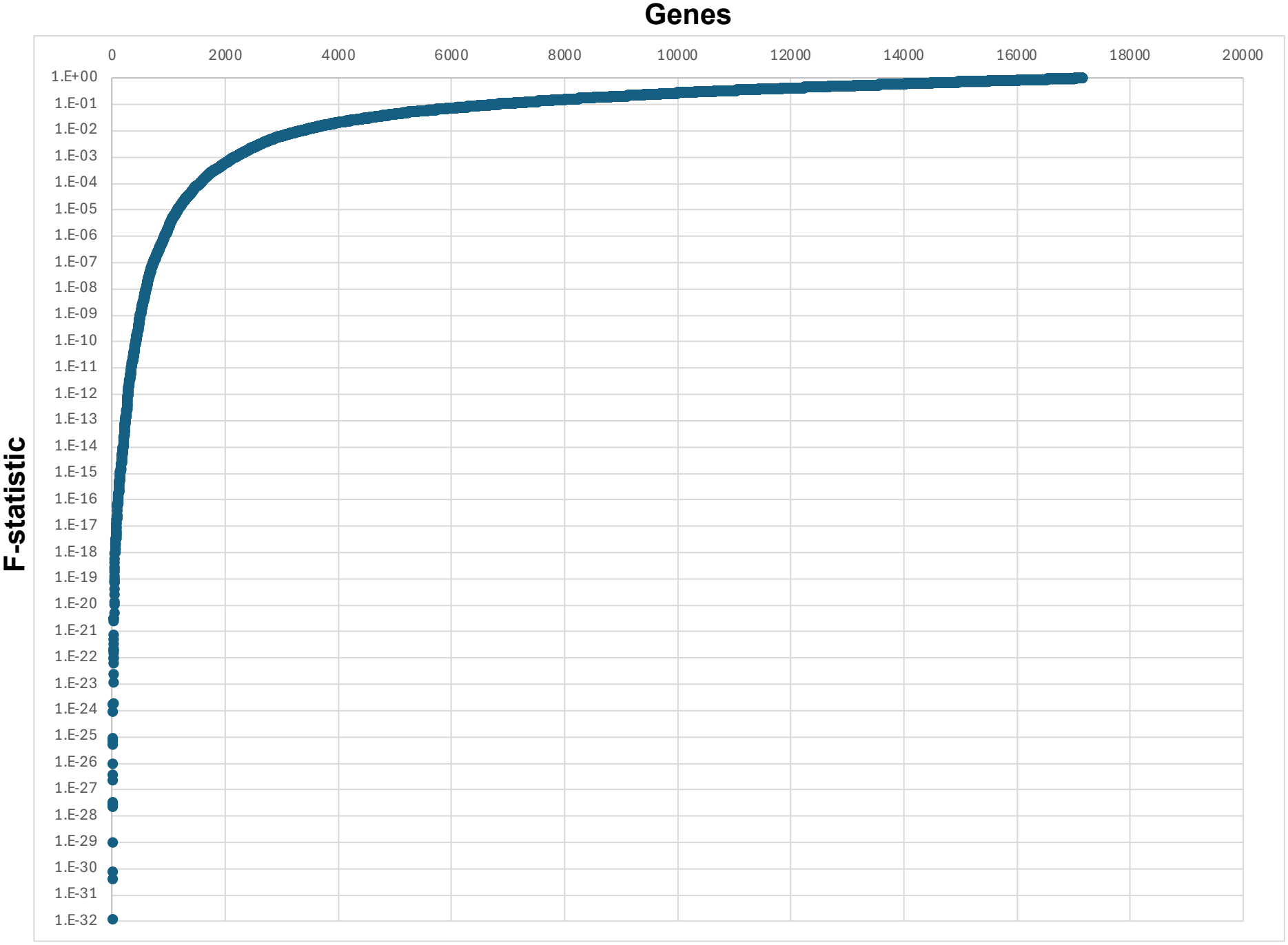
Distribution of ranked changes in transcriptional activity of genes across the ecdysone time-course. The F-statistic for all pairwise comparisons in voom/limma differential analysis of RNAPII-S2p signal across the bodies of 17,162 genes (excluding genes on the *Y* chromosome as Kc167 cells are derived from female embryos). An F-statistic of 10^−4^ was chosen as the knee of the plot and was assigned as alpha. This infers 1,550 genes with significant changes across the time-course.

**Supplementary Figure 2.**
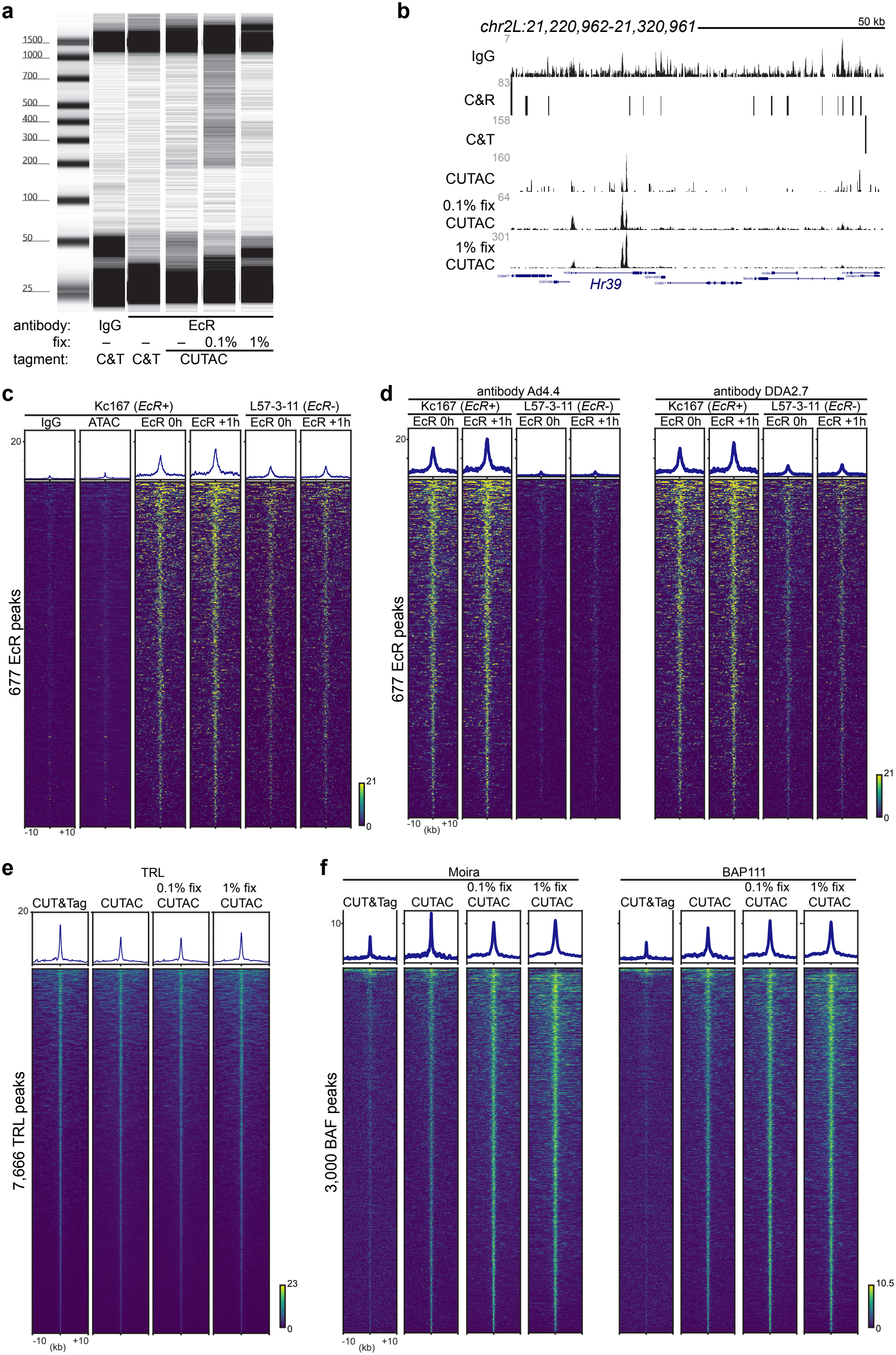
Validation of an improved CUT&Tag protocol for chromatin factor profiling. (a) Agilent tapestations for EcR profiling under modified conditions. Fresh (–) or lightly-fixed (0.1% formaldehyde for 1 minute, or 1% formaldehyde for 10 minutes) were used as material for CUT&Tag. Experiments used either standard CUT&Tag tagmentation buffer with 300 mM NaCl or CUTAC low-salt tagmentation buffer. Light fixation with CUTAC buffer improves yield. (b) Browser tracks for EcR across the hormone-responsive *Hr39* gene with modified CUT&Tag conditions. Light fixation with CUTAC buffer improves signal. (c) Heatmaps of signal across 677 called EcR peaks in Kc167 and in EcR-deficient L57-3-11 cells. Both pre-induction and induced cells have similar EcR signal across these sites, which is reduced in L57-3-11 cells. IgG and ATAC profiling have little signal across these sites. (d) Heatmaps of EcR signal with 2 additional antibodies in Kc167 and in EcR-deficient L57-3-11 cells. Both pre-induction and induced cells have EcR signal, which is reduced in L57-3-11 cells. (e) Heatmaps of GAF signal across called GAF sites with modified CUT&Tag conditions. Signal and noise are similar in all conditions. (f) Heatmaps of BAF subunits Moira and BAP111 signals across called BAF peaks with modified CUT&Tag conditions. CUTAC buffer noticeably improves signal.

**Supplementary Figure 3.**
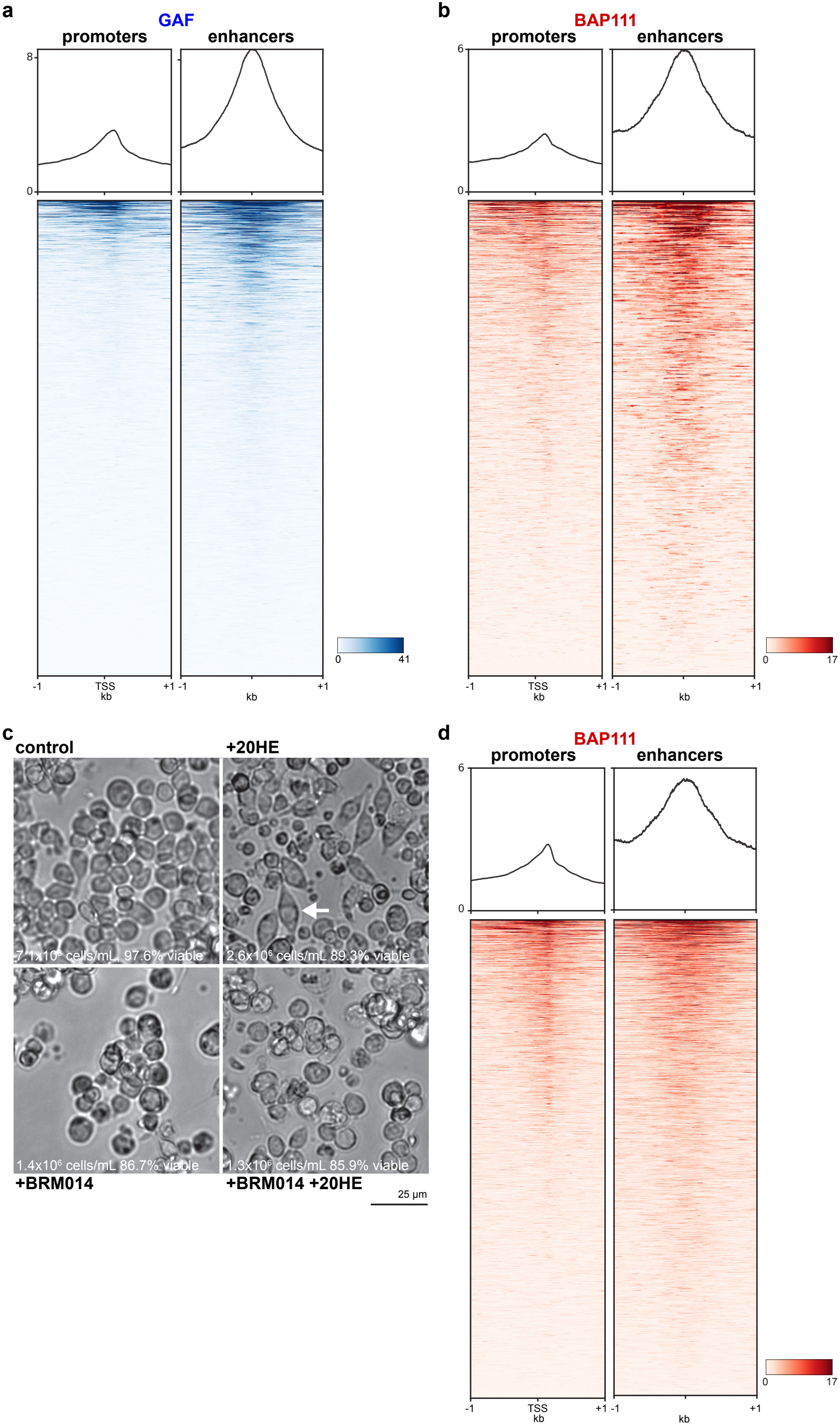
Distribution of GAF and BAP111 across enhancers and promoters and sensitivity of Kc167 cells to the BAF inhibitor BRM014. (a) Signal for the GAF transcription factor at enhancers and promoters in Kc167 cells. (b) Signal for the BAF subunit BAP111 at enhancers and promoters in Kc167 cells. (c) Imaging and cell counts for Kc167 cultures. Four cultures were seeded at the same time and imaged after 72 hours. DMSO or BRM014 was added to cultures 4 hours after seeding, and 20HE was added 7 hours after seeding. Control cultures expand ~6X after 72 hours, 20HE moderately inhibits proliferation and BRM014 completely inhibits proliferation. The 20HE hormone induces cell differentiation, apparent as elongated cells (arrow). Differentiation is blocked by BRM014 pretreatment. (d) Signal for the BAF subunit BAP111 at enhancers and promoters in BRM014-treated Kc167 cells.

